# CFTR dysfunction alters airway epithelial progenitor fate and ionocyte abundance through WNK- and Akt-signaling

**DOI:** 10.64898/2026.12.07.771960

**Authors:** Rhianna Lee-Ferris, Sriya Sridhar, Vania Teoh, Purushothama Rao Tata

## Abstract

The airway epithelium is constantly exposed to the external environment, yet how these cues shape progenitor fate decisions remains poorly understood. Here, we identify extracellular ionic conditions and their associated signaling pathways as regulators of airway ionocyte differentiation. A kinase inhibitor screen in primary human bronchial epithelial cells (HBECs) identified HA-100, a pan-inhibitor of protein kinase A, C, and G, as a compound that increased ionocyte numbers in a dose dependent manner. Subsequent manipulation of cAMP/PKA signaling implicated CFTR activity as a potential mediator of this response. Consistent with previous reports, we observed increased ionocyte abundance in CF airway cultures, accompanied by an expansion of ionocyte precursors, including tuft-ionocyte progenitor (TIP) cells and FOXI1+ pre-ionocytes. Pharmacologic inhibition of CFTR recapitulated this phenotype, supporting a model in which CFTR activity directly influences ionocyte differentiation. A screen of candidate stress-response pathways identified WNK and Akt signaling as important regulators of ionocyte abundance. Manipulating extracellular tonicity revealed opposing effects on ionocyte abundance, with hypertonic media reducing ionocyte numbers and hypotonic media increasing them. Inhibition of either WNK or Akt signaling blocked the response to hypotonic conditions and reduced ionocyte abundance in CF cultures. Together, these findings identify WNK and Akt signaling as mediators of environmentally responsive airway epithelial cell fate decisions and suggest a mechanism linking CFTR dysfunction to altered ionocyte differentiation.

## Introduction

The airway epithelium is continuously exposed to diverse environmental cues and must adapt its cellular composition to meet changing physiological demands^1–3^. While intrinsic transcriptional programs and niche-derived signals are established regulators of epithelial fate decisions, the mechanisms by which environment cues influence these decisions remains poorly understood. The airway epithelium is primarily composed of basal stem cells, secretory cells, and ciliated cells, which collectively facilitate mucociliary transport. Interspersed among these major cell types are rare cell populations, including tuft cells, pulmonary neuroendocrine cells (PNECs), and ionocytes, which together constitute less than 2% of the epithelium^4,5^.

Despite their exceedingly low abundance, tuft cells, PNECs, and ionocytes have specialized functions that enable the airway epithelium to sense and respond to its environment. Tuft cells are chemosensory cells that sense chemical cues and promote type 2 immune responses through mediators such as IL-25^6,7^. PNECs sense oxygen levels, mechanical stretch, and other environmental cues and release neurotransmitters and neuropeptides to communicate with nearby nerves, airway cells, and immune cells^8^. Ionocytes, characterized by their exceptionally high expression of CFTR, contribute to ionic homeostasis^4,5,9^. While these specialized cell types enable the airway epithelium to respond to environmental changes, how environmental cues, in turn, regulate their specification and abundance remain poorly understood.

Ionocyte abundance is elevated in cystic fibrosis (CF) raising the possibility that alterations in ionic homeostasis could influence epithelial fate decisions^10^. However, whether this increase is a direct consequence of CFTR dysfunction or a secondary manifestation of disease remains unclear. Further, the signaling mechanisms through which epithelial cells sense ionic perturbations and translate them into changes in cellular composition are unknown. Previous studies have identified a tri-potent (tuft-ionocyte-PNEC) progenitor and a bi-potent POU2F3+ tuft-ionocyte progenitor (TIP cells), that give rise to rare cell types^11–13^. Whether environmental signals act at the progenitor level or act directly on terminally differentiated cells remains unknown.

To identify signaling pathways that regulate rare cell abundance, we performed a microscopy based pharmacological screen of kinase modulators and quantified changes in tuft cell, PNEC, and ionocyte abundance. This screen implicated protein kinase A (PKA) signaling as a candidate regulator of ionocyte abundance. Given the established link between PKA signaling and CFTR activity^14^, we next investigated whether CFTR dysfunction directly contributes to ionocyte expansion. We further examined how changes in extracellular ionic conditions influence ionocyte differentiation and identified WNK and Akt signaling as key mediators of this response. Collectively, our findings reveal a mechanism by which the airway epithelium couples environmental ionic cues to epithelial fate decisions.

## Results

### Semi-throughput screen identifies a pan-Protein Kinase A, C, and G inhibitor as an ionocyte regulator

To identify regulators of rare cell fate, we performed a high throughput screen of kinase inhibitors in primary human bronchial epithelial cells (HBECs) differentiated at air-liquid interface (ALI). HBECs were cultured in 96-well transwell plates and treated from ALI day 0 (d0) to d24 with a library of kinase inhibitors (Cayman #28940). Cultures were fixed and whole-mount immunostaining was performed using antibodies against GNAT3 to mark tuft cells, TUJ1 to mark PNECs, and BSND to mark ionocytes. Rare cell abundance was then quantified by plate Z-scores and compounds with |Z| > 2 were prioritized for follow-up (Fig 1A-C). Among these hits, HA-100 produced a dose-dependent increase in ionocytes but no change in PNECs or tuft cells (Fig 1D; Supplemental Fig 1A-B). At 10µM, HA-100 significantly increased both BSND+ ionocytes at ALI d24 and POU2F3+ TIP cells at ALI d10, suggesting that this perturbation acts early in ionocyte differentiation (Fig 1E-J).

**Figure 1:**
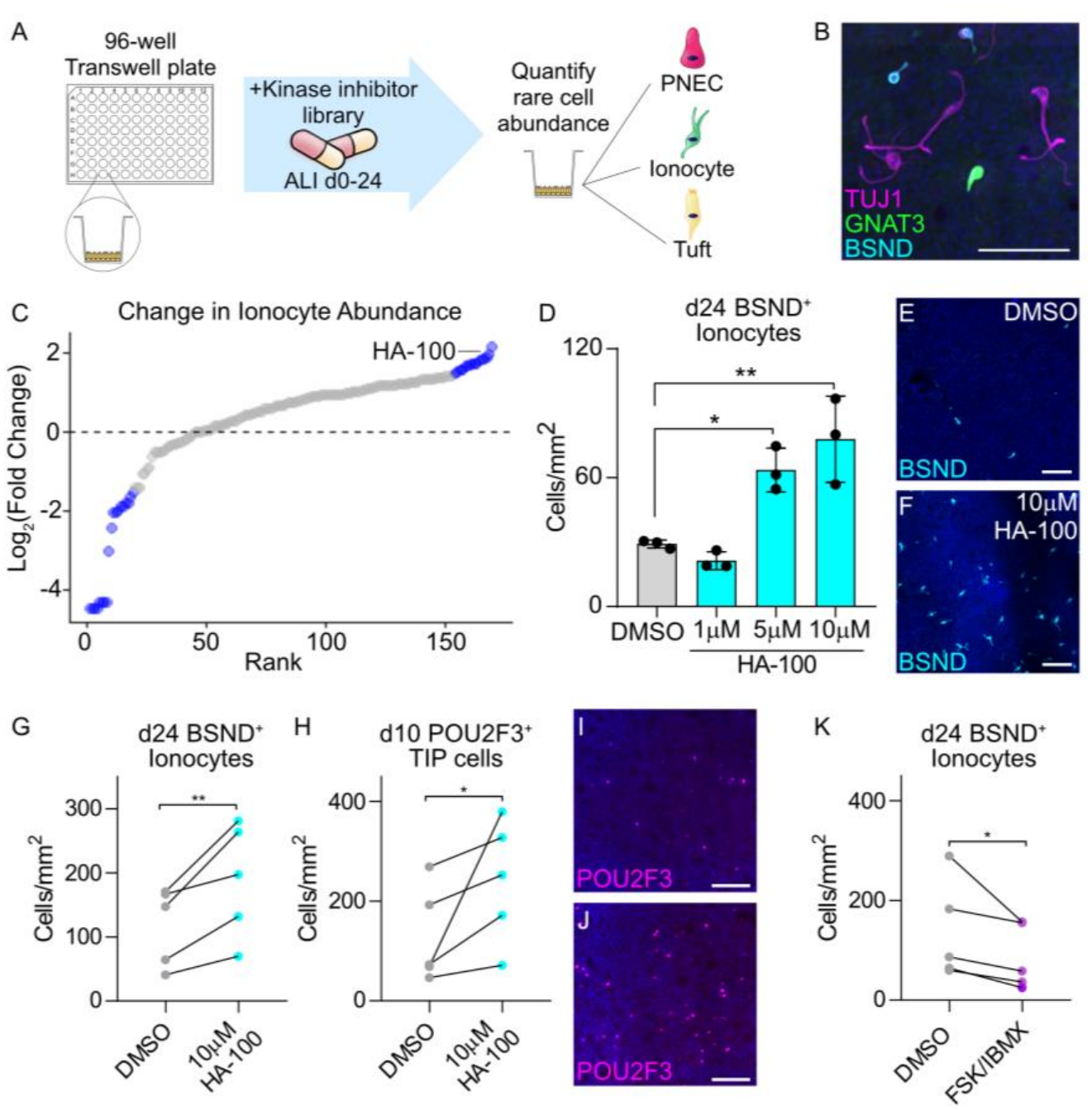
Kinase modulator screen identifies HA-100 as a regulator of ionocyte abundance. A) Schematic of kinase modulator screen in primary HBEC ALI cultures. B) Representative immunostaining from the kinase modulator screen. Each culture was stained for TUJ1 to mark PNECs, GNAT3 to mark tuft cells, and BSND to mark ionocytes. C) Log2(fold change) of Z-scores for changes in ionocyte abundance. Blue points highlight compounds with |Z|>2. D) Quantitation of BSND+ ionocytes at ALI d24 after treatment with DMSO or 1, 5, or 10µM HA-100. N=1 donor; three replicates per donor. E-F) Representative immunostaining for BSND+ ionocytes at ALI d24 after treatment with DMSO (E) or 10µM HA-100 (F). G-H) Quantitation of BSND+ ionocytes at ALI d24 (G) or POU2F3+ TIP cells at ALI d10 (H) in ALI cultures treated with DMSO or 10µM HA-100. G-H) N=5 donors; one replicate per donor. I-J) Representative immunostaining for POU2F3+ TIP cells in d10 ALI cultures treated with DMSO (I) or 10µM HA-100 (J). K) Quantitation of BSND+ ionocytes in d24 ALI cultures treated with DMSO or 5µM FSK + 100µM IBMX. N=5 donors; one replicate per donor. All scale bars = 100µm. D) One-way ANOVA with Dunnett post-test. G, H, and K) Paired t-test.

HA-100 targets Protein Kinase A, C, and G (PKA, PKC, and PKG, respectively), identifying a pathway rather than a specific effector. Between these three targets, PKA stood out since it is the canonical upstream activator of CFTR^14^. CFTR has two established connections to ionocytes. First, CFTR is highly expressed in ionocytes^4,5^, and second, bronchial tissues from people with cystic fibrosis (CF), a disease caused by CFTR dysfunction, display an expansion of ionocytes^10^. Thus, we hypothesized that PKA inhibition could be driving HA-100’s effect. Toward this end, we then asked whether activating PKA (and indirectly, CFTR) would alter ionocyte abundance. We treated cells with DMSO or a combination of 5µM FSK and 100µM IBMX to activate adenylyl cyclase and to prevent cAMP degradation, respectively. FSK/IMBX treatment significantly decreased ionocyte abundance compared with DMSO-treated controls (Fig 1K). Collectively, these results nominate PKA, and downstream CFTR, as candidate effectors.

### CFTR loss of function acts at the TIP cell level to drive the same phenotype

Recent work from Cai et al., described an increase in ionocytes in CF bronchial tissues and CF ALI cultures when compared to non-CF controls^10^. However, this study did not assess early rare cell progenitor states. In agreement with previous work, we also observed an increase in BSND+ ionocytes at ALI d24 in CF ALI cultures, as well as an increase in POU2F3+ TIP cells and FOXI1+ pre-ionocytes at ALI d10, indicating that rare cell dynamics are shifted as early as day 10 in CF tissues (Fig 2A-C). Taken together with PKA modulation results, we hypothesized that these changes in rare cell dynamics were directly attributable to loss of CFTR function. To test this, we performed paired comparisons in non-CF donors treated with an allosteric inhibitor of CFTR (5µM CFTRinh-172) or a DMSO control. CFTR inhibition promoted an increase in BSND+ ionocytes at ALI d24 and POU2F3+ TIP cells and FOXI1+ pre-ionocytes at ALI d10 (Fig 2D-F). Given the early shift in TIP cell numbers, we next wondered if treatment from ALI d0-10 was sufficient to drive changes in ionocyte numbers at d24. We treated ALI cultures with CFTRinh-172 from ALI d0-10 before switching to DMSO from ALI d11-24, and compared to cultures treated with DMSO or CFTRinh-172 from ALI d0-24. The d0-10 treatment trended towards increased ionocytes, with an even greater increase seen upon CFTR inhibition from d0-24 (Fig 2G). Finally, we confirmed that these results could be attributed to CFTR functional inhibition rather than an off-target effect of the drug. We treated ALI cultures from CF donors with DMSO or CFTRinh-172 and found no change in ionocyte abundance at ALI d24 (Fig 2H). Taken together, these data suggest that CFTR loss of function is sufficient to drive changes in rare cell dynamics as early as the TIP cell stage.

**Figure 2:**
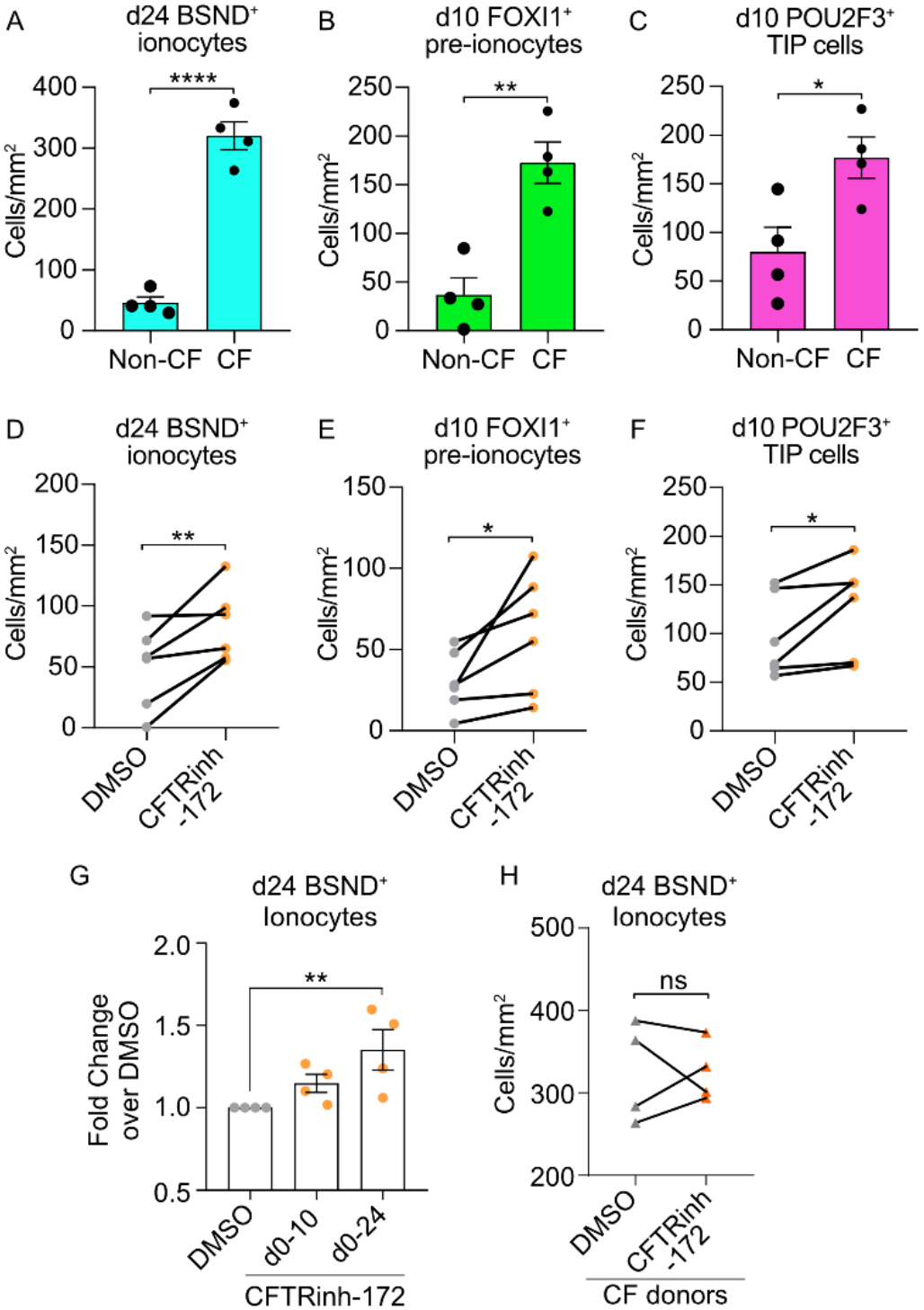
CFTR function regulates ionocyte abundance. A-C) Quantitation of BSND+ ionocytes at ALI d24 (A) or FOXI1+ pre-ionocytes (B) or POU2F3+ TIP cells (C) at ALI d10 in ALI cultures from non-CF versus CF donors. N=4 donors per genotype; one replicate per donor. D-F) Quantitation of BSND+ ionocytes at ALI d24 (D) or FOXI1+ pre-ionocytes (E) or POU2F3+ TIP cells (F) at ALI d10 in non-CF ALI cultures treated with DMSO or 5µM CFTRinh-172. N=6 donors; one replicate per donor. G) Quantitation of BSND+ ionocytes in d24 ALI cultures treated with DMSO from d0-24, 5µM CFTRinh-172 from d0-10 followed by DMSO from d11-24, or 5µM CFTRinh-172 from d0-24. H) Quantitation of BSND+ ionocytes at ALI d24 in CF ALI cultures treated with DMSO or 5µM CFTRinh-172. G-H) N=4 donors; one replicate per donor. A-C) Unpaired t-test. D-F and H) Paired t-test. G) Paired one-way ANOVA with Dunn’s multiple comparison test.

### WNK signaling as a candidate sensor of CFTR loss of function

We then asked how the airway epithelium might sense CFTR loss of function and hypothesized that CFTR dysfunction might activate a stress response pathway. Thus, we used small molecule inhibitors to investigate stress-responsive transcriptional regulation via AP-1 factors (10µM T-5224), stress-activated protein kinase signaling through the JNK pathway (1µM SP600125), osmotic stress-responsive p38 MAPK signaling (1µM BIRB796), and ionic/osmotic stress signaling through the WNK-SPAK/OSR pathway (0.3µM WNK463). Because CFTR loss of function prompted an increase in TIP cells, we hypothesized that inhibiting a downstream stress response pathway would decrease TIP cell number and blunt a response to CFTRinh-172 treatment.

Blocking either AP-1 transcription or the JNK pathway using the small molecule inhibitors T-5224 and SP600125, respectively produced no change in TIP cell number and did not prevent an increase in TIP cells by CFTR inhibitor (Fig 3A-B). p38/MAPK inhibition using BIRB796 had the opposite of the predicted effect, with a trend towards increased TIP cells (Fig 3C). However, WNK pathway inhibition significantly reduced the number of TIP cells and blocked any response to CFTR inhibitor (Fig 3D). We then measured the number of BSND+ ionocytes at ALI d24 and again, saw a decrease in mature ionocytes upon treatment with WNK463 and no response to CFTR inhibitor (Fig 3E). Thus, we hypothesized that the WNK-SPAK/OSR pathway could play a role in ionocyte specification and response to CFTR dysfunction.

**Figure 3:**
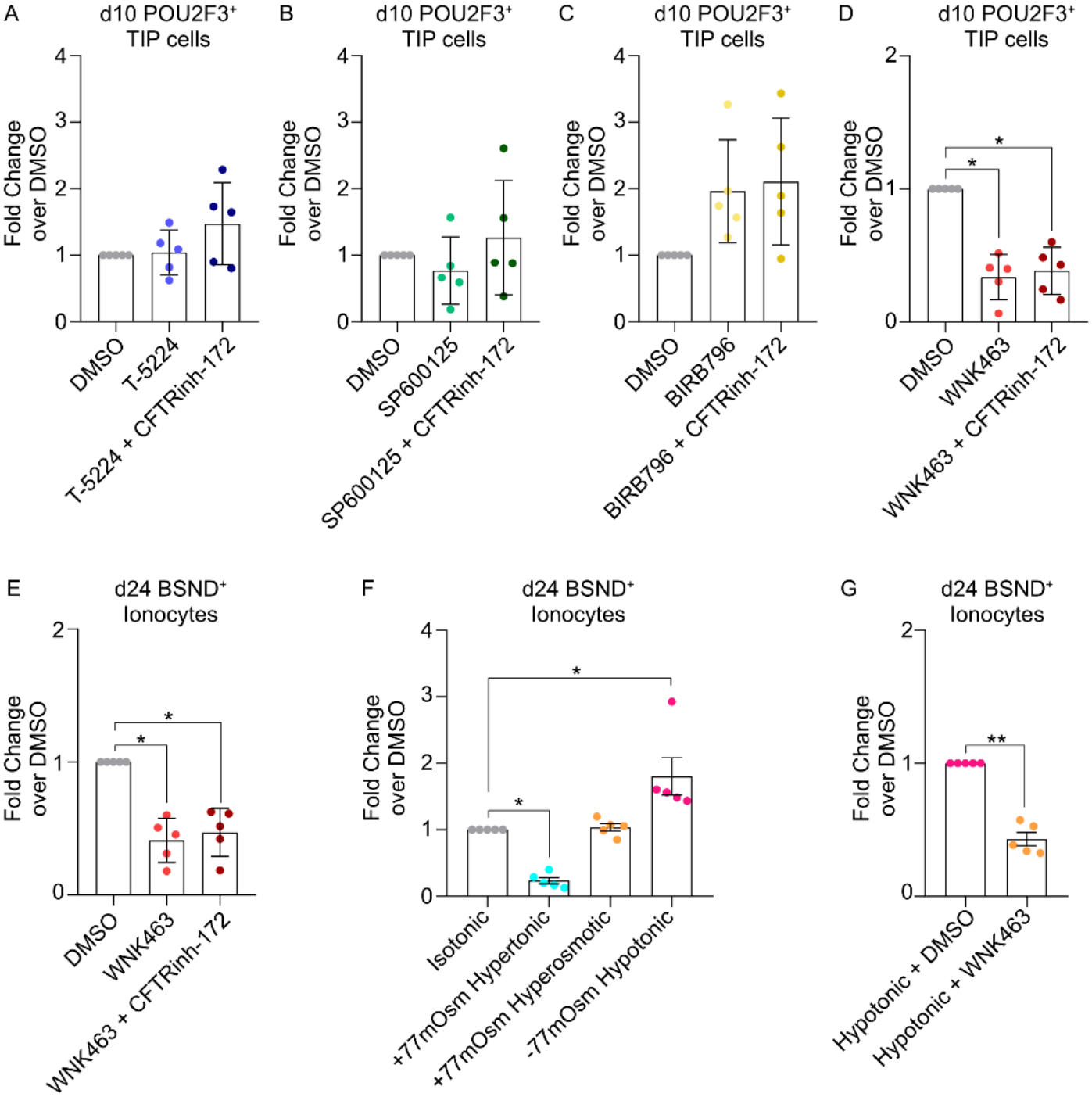
WNK signaling regulates ionocyte abundance. A-D) Quantitation of POU2F3+ TIP cells after treatment with stress pathway inhibitors, including 10µM T-5224 (A), 1µM SP600125 (B), 1µM BIRB796 (C), or 0.3µM WNK463, alone or in combination with 5µM CFTRinh-172. E) Quantitation of BSND+ ionocytes at ALI d24 in cultures treated with DMSO, 0.3µM WNK463, or 0.3µM WNK463 + 5µM CFTRinh-172. F) Quantitation of BSND+ ionocytes at ALI d24 in cultures fed with isotonic media, +77mOsm hypertonic media (NaCl), +77mOsm hyperosmotic media (mannitol), or -77mOsm hypotonic media (H_2_O). G) Quantitation of BSND+ ionocytes at ALI d24 in cultures treated with DMSO or 0.3µM WNK463 in hypotonic media. A-F) Paired one-way ANOVA with Dunn’s multiple comparison test. G) Paired t-test. A-G) N=5 donors; one replicate per donor. All data presented as fold change over DMSO.

### Ionocyte abundance is responsive to the extracellular ionic environment

WNK kinases and their downstream targets (SPAK and OSR1) regulate ionic homeostasis in several tissues throughout the body^15,16^. The canonical signaling cascade begins when intracellular chloride concentrations decrease, leading to WNK kinase activation, followed by SPAK/OSR1 kinase activation, which phosphorylate ion transporters to restore ionic homeostasis. Thus, we investigated whether ionocyte abundance is responsive to changes in chloride concentrations.

In recent work by Engelhardt and colleagues, both hypertonic and hypotonic culture media spurred ionocyte expansion in the ferret airway epithelium^17^. Using a similar approach, we cultured human ALI cultures in hypertonic media prepared by adding NaCl (+77mOsm). In contrast to ferret airway epithelium, hypertonic media significantly reduced ionocyte abundance in human ALI cultures compared to controls (Fig 3F). In addition to increasing chloride concentrations, NaCl addition also changed increased media osmolarity. Thus, to determine whether the reduction in ionocytes were due to changes in ionic content or changes in osmolarity, we also treated cultures with hyperosmotic media (+77mOsm) prepared by adding mannitol. Under these conditions, ionocytes abundance was no different than controls (Fig 3F).

Finally, we cultured human ALI cultures in hypotonic media by adding distilled H2O (-77mOsm). Hypotonic culture significantly increased ionocyte abundance by approximately two-fold (Fig 3F). Under all conditions, α-Tubulin+ ciliated cells and CCSP+ secretory cells were present, indicating that these treatments did not cause widespread differentiation defects or changes in culture viability (Supplemental Fig 2). Importantly, diluting media with water also changes the concentration of multiple extracellular ions and other media components. Thus, to investigate the potential role of chloride and WNK signaling in this response, we treated cultures with either DMSO or 0.3µM WNK463 in hypotonic media (Fig 3G). WNK inhibition reduced ionocyte abundance by approximately half, suggesting that WNK signaling mediates the increase in ionocyte number observed with hypotonic media. Taken together, the lack of response to hyperosmotic conditions, the bidirectional response to hypertonic and hypotonic conditions, and the sensitivity of the hypotonic response to WNK inhibition indicate that the ionocyte abundance is highly responsive to ionic conditions and that WNK signaling plays an important role in regulating ionocyte abundance.

### Akt signaling mediates WNK-dependent regulation of ionocyte abundance

WNK signaling is best characterized for its role in regulating ion transporter expression and function^15,16^. However, our data suggest that WNK signaling may also regulate cell fate decisions in the airway epithelium. In addition to its canonical role, WNK signaling has been implicated in regulating PI3K-Akt signaling in several cell types, although the directionality of this relationship appears to be context-dependent^18–20^.

Since WNK signaling is implicated in both ionocyte differentiation and Akt signaling, we asked whether Akt signaling also affects ionocyte differentiation. To test this, we treated ALI cultures with 1µM GSK690693, a potent Akt inhibitor, alone or in combination with CFTRinh-172 and compared with a DMSO-treated control. GSK690693 treatment significantly reduced the number of POU2F3+ TIP cells at ALI d10 and BSND+ ionocytes at ALI d24, and this effect was not rescued by CFTRinh-172 treatment (Fig 4A-B). We next compared ALI cultures treated with 1µM GSK690693 or 0.3µM WNK463 to combined treatment with both inhibitors. Combining WNK463 and GSK690693 did not further reduce ionocyte number compared to either inhibitor alone, suggesting that WNK and Akt may act through a shared pathway (Fig 4C). Importantly, WNK463 did not significantly alter differentiation of α-Tubulin+ ciliated cells or CCSP+ secretory cells, however GSK690693 treatment reduced ciliated cell abundance and increased CCSP+ signal (Supplemental Fig 3).

**Figure 4:**
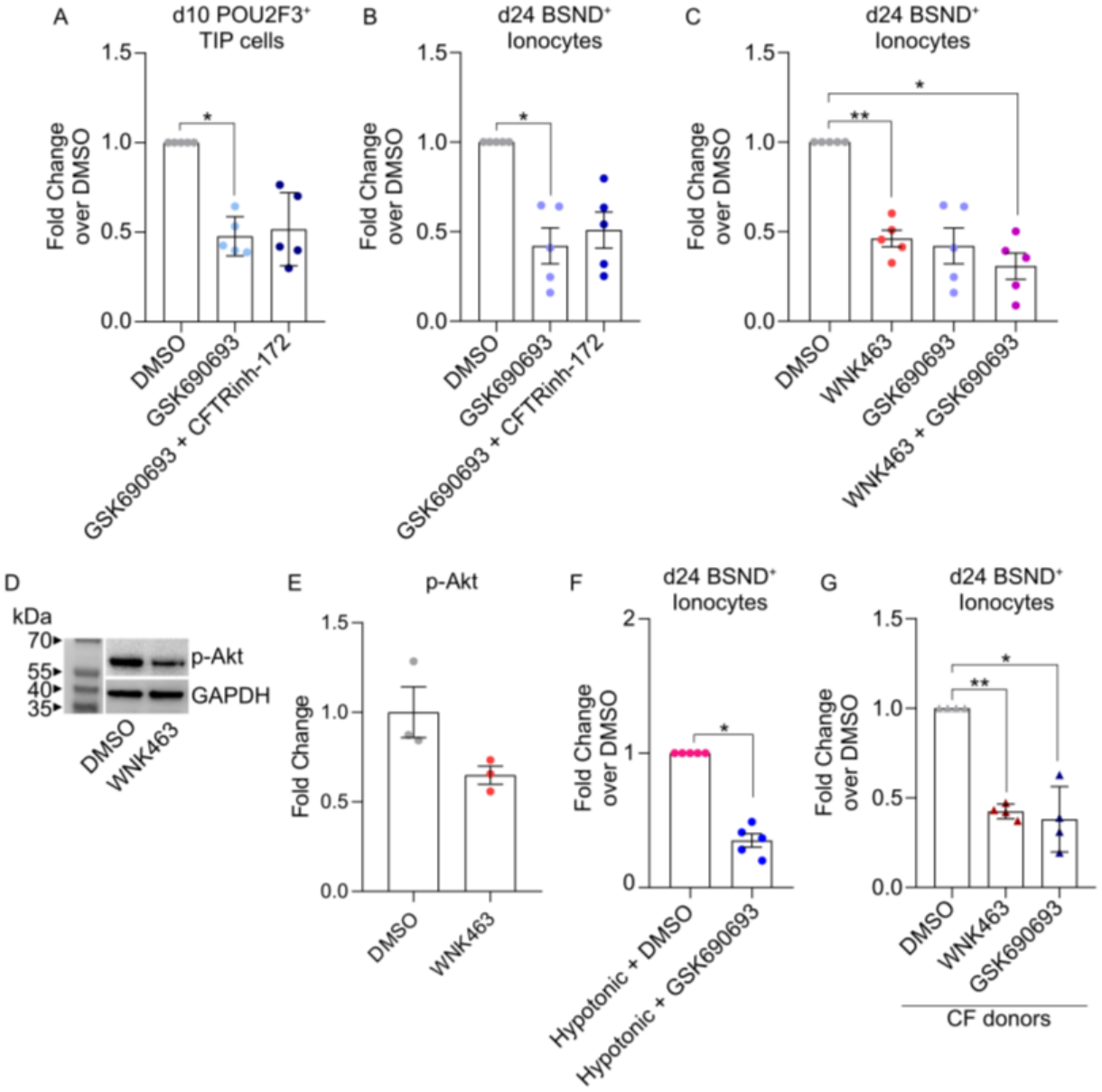
Akt regulates ionocyte abundance downstream of WNK signaling. A-B) Quantitation of POU2F3+ TIP cells at ALI d10 (A) and BSND+ ionocytes at ALI d24 (B) in cultures treated with 1µM GSK690693 alone or in combination with 5µM CFTRinh-172 compared to DMSO control. C) Quantitation of BSND+ ionocytes at ALI d24 in cultures treated with 0.3µM WNK463, 1µM GSK690693, or 0.3µM WNK463 + 1µM GSK690693 compared to DMSO control. A-C) N=5 donors; one replicate per donor. D) Representative western blot for p-Akt and GAPDH in primary HBECs treated with DMSO or 0.3µM WNK463. E) Quantitation of p-Akt western blot. N=3 donors, one replicate per donor. F) Quantitation of BSND+ ionocytes in d24 ALI cultures treated with DMSO or 1µM GSK690693 in hypotonic media. N=5 donors; one replicate per donor. G) Quantitation of BSND+ ionocytes at ALI d24 in cultures from CF donors treated with DMSO, 0.3µM WNK463 or 1µM GSK690693. N=4 donors; one replicate per donor. A-C and G) Paired one-way ANOVA with Dunn’s multiple comparison test. E-F) Paired t-test. All data presented as fold change over DMSO.

We hypothesized that in this context, Akt may act downstream of WNK signaling. Thus, to test this, we treated primary HBECs with either DMSO or 0.3µM WNK463 for 1 hour and measured phospho-Akt (p-Akt) abundance by western blot. Though not significant, there was a trend toward reduced p-Akt in cells treated with WNK463, suggesting that WNK signaling may act upstream of Akt signaling (Fig 4D-E). This directional regulation was also demonstrated in work from Zhang and colleagues who showed WNK1-dependent Akt phosphorylation following hypotonic challenge in rat smooth muscle cells^19^. In our system, hypotonic culture prompted an increase in ionocyte abundance over baseline. Thus, we asked whether Akt inhibition could blunt this effect. We treated ALI cultures in hypotonic media in the presence of DMSO or 1µM GSK690693. Indeed, Akt inhibition significantly reduced ionocyte abundance compared to hypotonic media alone (Fig 4F). Finally, we tested whether inhibiting either WNK or Akt signaling would also reduce the elevated ionocyte numbers seen in CF cultures. Both 0.3µM WNK463 and 1µM GSK690693 significantly reduced ionocyte abundance in CF cultures compared with DMSO-treated controls (Fig 4G). Together, these data suggest that WNK and Akt signaling regulate rare cell abundance at the TIP cell state with downstream effects on mature ionocyte abundance.

## Discussion

Ionocytes were first identified as CFTR-rich cells^4,5^, though their contribution to airway electrophysiology has been challenging to define due to their exceedingly low abundance. The story had been further complicated by conflicting knockout (KO) results in which ionocyte loss led to an increase in CFTR function in mice, a decrease in CFTR function in ferret cultures, and no change in primary human cultures^4,11,21^. There is growing evidence that ionocytes may be absorptive^17,22–24^, meaning loss of CFTR function would be expected to reduce intracellular chloride availability, nominating WNK signaling as a sensor of CFTR dysfunction.

Previous work has reported an increase in ionocytes in CF tissues and ALI cultures^10^. In addition to increased ionocytes, we also observed an increase in ionocyte precursors, including TIP cells and FOXI1+ pre-ionocytes. We also found that pharmacologic inhibition of CFTR was sufficient to reproduce these phenotypes. This suggests that the ionocyte expansion observed in CF is at least partially attributable to CFTR loss of function rather than secondary features of the disease (e.g., chronic inflammation). This lineage shift is already apparent at the TIP cell stage, suggesting CFTR dysfunction alters the size of the progenitor population from which ionocytes arise. Broadly, our data suggest that TIP cells may represent a tunable population through which the airway epithelium can adjust the abundance of rare cell types in response to physiological needs.

WNK kinases regulate ion transport through downstream SPAK/OSR1 signaling and have typically been studied under acute inhibition^15,16^. However, our findings identify an additional role for WNK signaling in regulating epithelial composition. Here, WNK inhibition reduced ionocyte abundance and blocked the increase induced by CFTR inhibition. Although distinct from its canonical role in ion transport, WNK signaling has also been implicated in regulating the balance of specialized cell types in the kidney. In a model of pseudohypoaldosteronism type II, a missense mutation in WNK4 shifted the balance between a- and b-intercalated cells, an ion channel-rich cell type thought to play a similar role to pulmonary ionocytes^25^. Together, these findings suggest that WNK signaling may regulate ion transport both acutely, and chronically, by regulating the abundance of ion transporting cells.

We’ve shown that WNK kinases respond to changes in intracellular chloride by shifting ionocyte abundance. Thus, we next wondered if we’d see similar changes in epithelial composition by manipulating extracellular ionic conditions. Indeed, hypertonic conditions reduced ionocyte abundance while hypotonic conditions increased it. This contrasts with findings in ferret airway cultures where both hypertonic and hypotonic conditions induced ionocyte expansion, potentially reflecting a species-specific difference^17^. Importantly, we also found that WNK inhibition blocked the increase in ionocytes under hypotonic conditions. This is reminiscent of studies in frog skin, where environmental salinity influences the abundance of ion transporting cells^26,27^.

In this study, Akt emerged as an additional regulator of ionocyte abundance. Several studies have described Akt acting upstream of WNK1 through phosphorylation at the T60 residue^28,29^. However, recent work has also demonstrated Akt phosphorylation downstream of WNK1 signaling^18,19^. Our data is consistent with WNK and Akt acting through a shared pathway, with combined WNK and Akt inhibition producing a similar response to inhibition of either pathway alone. Moreover, we demonstrate that ionocyte expansion due to hypotonic conditions (a known WNK-driven phenomenon) was blocked by either WNK inhibition or Akt inhibition. Our data suggest that WNK may be upstream of Akt signaling. However, we did not assess whether Akt may also be upstream of WNK or demonstrate a direct interaction in this work. Assessing Akt phosphorylation following WNK pathway inhibition remains an important future direction.

Here, we demonstrate that the ionocyte expansion observed in CF is likely a consequence of CFTR dysfunction. Though the added ionocytes are still lack functional CFTR, the compensatory increase in ionocytes hints at the crucial role these cells play in establishing ionic homeostasis in the airways. Given that ionocytes express other ion channels beyond CFTR, the broader effects of ionocyte expansion remain to be seen. Ultimately, this work points towards a previously unrecognized role of CFTR in regulating airway epithelial composition through early progenitor populations.

This study has several limitations. Because CFTR dysfunction caused shifted TIP cell abundance as early as day 10, our proposed model requires that CFTR is functional in early progenitor populations. This is partially addressed by a study demonstrating CFTR function in primary HBEC cultures as early as ALI day 1^30^. However, whether functional CFTR is expressed in basal cells, TIP cells, or both remains unexplored. We and others have proposed that basal cells give rise to TIP cells which can then self-renew and give rise to mature rare cell types including tuft cells, ionocytes, and potentially PNECs^12^. Although we identified an increase in TIP cell abundance, the mechanism of expansion remains unknown and could reflect increased basal-to-TIP cell conversion, increased TIP cell proliferation, increased TIP cell survival, or reduced TIP cell turnover. Defining the precise mechanism of TIP cell expansion represents a future direction of this work. Of the four WNK isoforms, only WNK1 and WNK2 are expressed in the airway epithelium, with distinct cell type-specific expression patterns^31^. Because WNK463 inhibits all WNK isoforms, future studies using isoform-specific perturbation could identify which WNK isoforms regulate ionocyte abundance and help narrow down the cell populations in which CFTR dysfunction is sensed.

Overall, this work suggests that the airway epithelium can shift composition in response to functional demands. CFTR dysfunction is associated with an increase in ionocyte abundance and an expansion of ionocyte progenitors, suggesting that these shifts happen early in the ionocyte differentiation process. WNK and Akt emerge as important regulators of ionocyte abundance and responses to altered extracellular ionic conditions. Collectively, these findings reveal a previously underappreciated connection between ion transport, signaling pathways, and airway epithelial composition.

## Methods

### Cell culture

Primary HBECs obtained from non-CF and CF donors were expanded as previously described^32^, substituting hSFFF medium^33^ for bronchial epithelial growth medium (BEGM). Transwells (Corning Cat. #7369 or 3470) were precoated with 5% Matrigel (Corning Cat. #354230) before seeding cells in hSFFF medium. Cells were then switched to Pneumacult ALI medium (STEMCELL Technologies Cat. #05001) upon transition to air-liquid interface culture. For drug treatments, compounds were added to the basolateral compartment beginning at ALI d0 throughout the duration of culture. For the kinase inhibitor screen, 96-well transwell plates (Corning Cat. #7369) were treated with a comprehensive kinase screening library (Cayman Cat. #28940) by first diluting the compounds to a 10x stock in Pneumacult ALI media in a 96-well plate (ThermoFisher; Cat. #130188), then adding 20ul of 10x stock to 180ul basolateral media for a 10µM final concentration. Hypotonic culture media (-77mOsm) was prepared by diluting Pneumacult ALI medium with distilled deionized water (75% media/25% water). Hypertonic and hyperosmotic culture media (+77mOsm) was prepared by adding NaCl or mannitol, respectively.

### Whole-Mount Immunostaining, Imaging, and Quantitation

Cultures were fixed for 15 minutes in 4% paraformaldehyde and stained with antibodies against BSND (Abcam Cat. #ab196017; 1:250), GNAT3 (Novus Cat. #NBP1-20926; 1:100), TUJ1 (Biolegend Cat. #801208; 1:100), POU2F3 (Cell Signaling Cat. #36135S; 1:250), and FOXI1 (Abcam Cat. #ab20454; 1:250) using species-specific secondary antibodies as previously described^34^. Cultures were imaged using either an Olympus FV4000 confocal microscope or an Olympus VS-200 slide scanner. Cells were manually counted using the point tool in ImageJ and normalized to area.

### Western blot analysis

Cells were rinsed with cold PBS and lysed in a buffer containing 50mM Tris (pH 7.0), 50mM KCl, 2mM EDTA, 0.2% SDS, and 0.5% Triton X-100 with a Halt protease and phosphatase inhibitor cocktail (Thermo Fisher Scientific Cat. #1861280). Lysates were then sonicated for two 10 second intervals and stored in -80°C. The protein concentration was determined using the Pierce BCA protein assay (ThermoFisher Cat. #23227). For each sample, 20μg protein was loaded onto a 4-20% gradient polyacrylamaide gel (BioRad Cat. #4568094) and transferred onto a PVDF membrane. To quantify p-Akt expression, blots were incubated with anti–p-Akt antibody (Cell Signaling Technology, Cat. # 9271; 1:1000) and anti-GAPDH (ProteinTech Cat. #60004-1g; 1:2000), followed by peroxidase-linked goat anti–Rabbit IgG (Southern Biotech Cat. #4030-05; 1:2000) and goat anti–mouse IgG (H+L) DyLight800 (LI-COR Biosciences Cat. #926-32210; 1:2000). Signals were detected using Pierce ECL Western Blotting Substrate (ThermoFisher Cat. # 32209) and imaged using an BioRad ChemiDoc MP imaging system. Western blot images were cropped around the known molecular weight of the respective proteins and quantified in ImageJ.

### Statistics

Data were visualized and statistics performed using GraphPad Prism 8 or R. Data are reported as mean ± SE. Paired t-test or one-way ANOVA with Tukey post-test were performed where indicated. Unpaired t-test was performed only when comparing CF and non-CF donors.

## Acknowledgements

We acknowledge and thank the BioRepository and Precision Pathology Center (BRPC), a shared resource of the Duke University School of Medicine. We also thank the UNC airway biocore for providing HBECs from healthy and CF donors and the UNC Marsico Lung Insitute for providing access to the VS200 slide scanner. This work is supported by funding from NHLBI/NIH (R01HL153375) and the Cystic Fibrosis Foundation (CFF) (LEE25F0-BASBAUM and #009666225).

