## Supplemental Fig for "CFTR dysfunction alters airway epithelial progenitor fate and ionocyte abundance through WNK-and Akt-signaling"

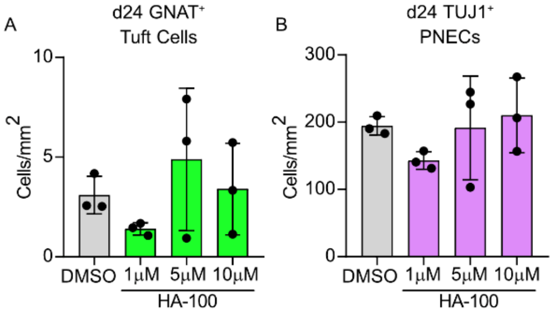


*Supplemental Figure 1: HA-100 effects on tuft cells and PNECs.* A-B) Quantitation of GNAT+ tuft cells (A) and TUJ1+ PNECs (B) at ALI d24 following treatment of HBEC ALI cultures with DMSO or 1, 5, or 10µM HA-100. A-B) N=1 donor; three replicates per donor. One-way ANOVA with Dunnett post-test.

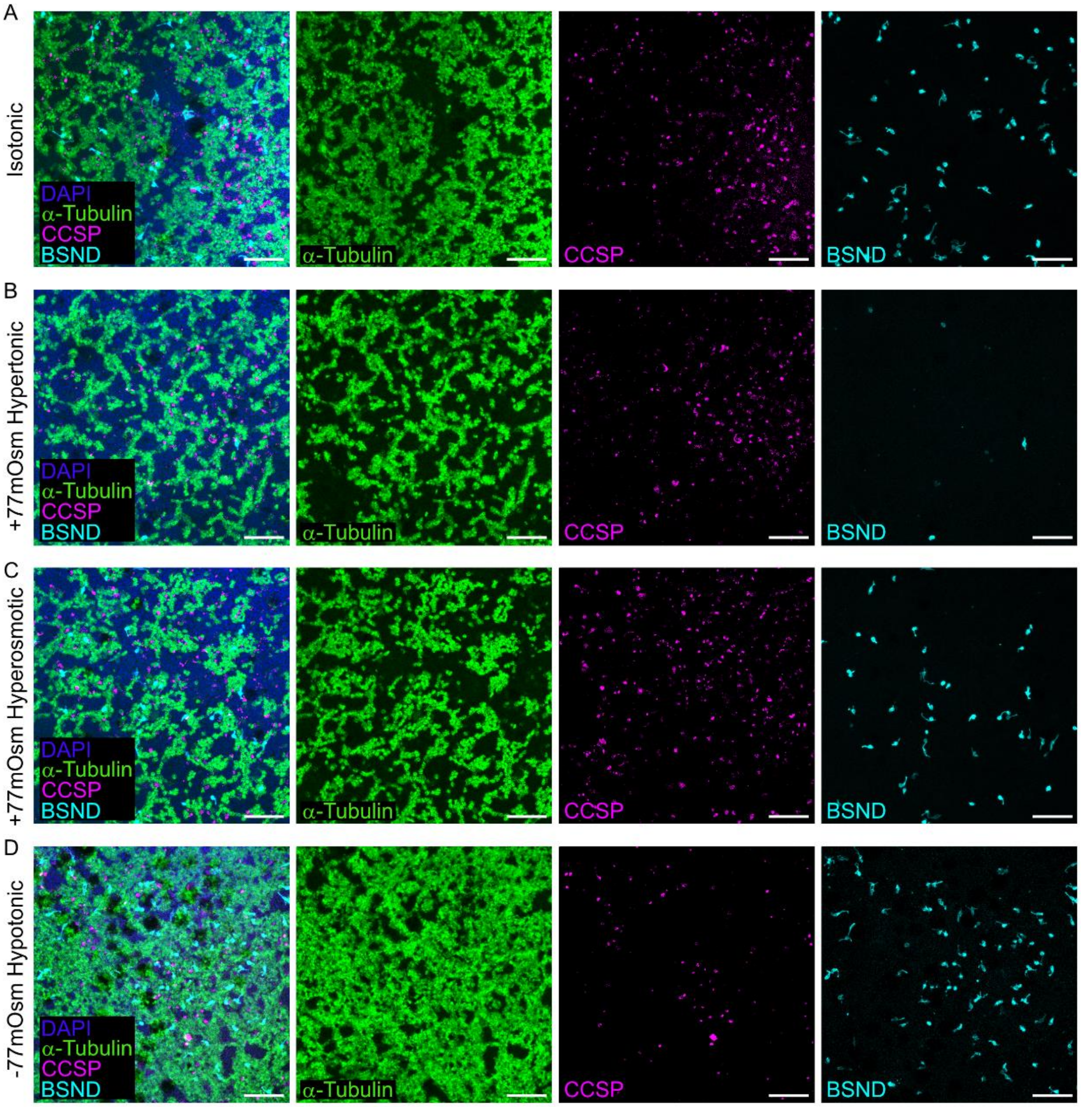


*Supplemental Figure 2: ALI cultures remain well differentiated under hypertonic, hyperosomotic, and hypotonic conditions.* A-D) Representative whole-mount immunostaining of α-tubulin+ ciliated cells, CCSP+ secretory cells, and BSND+ ionocytes in HBECs cultured under isotonic (A), +77mOsm hypertonic (B), hyperosmotic (C), and hypotonic (D) conditions from ALI d0-24. All scale bars = 100µm.

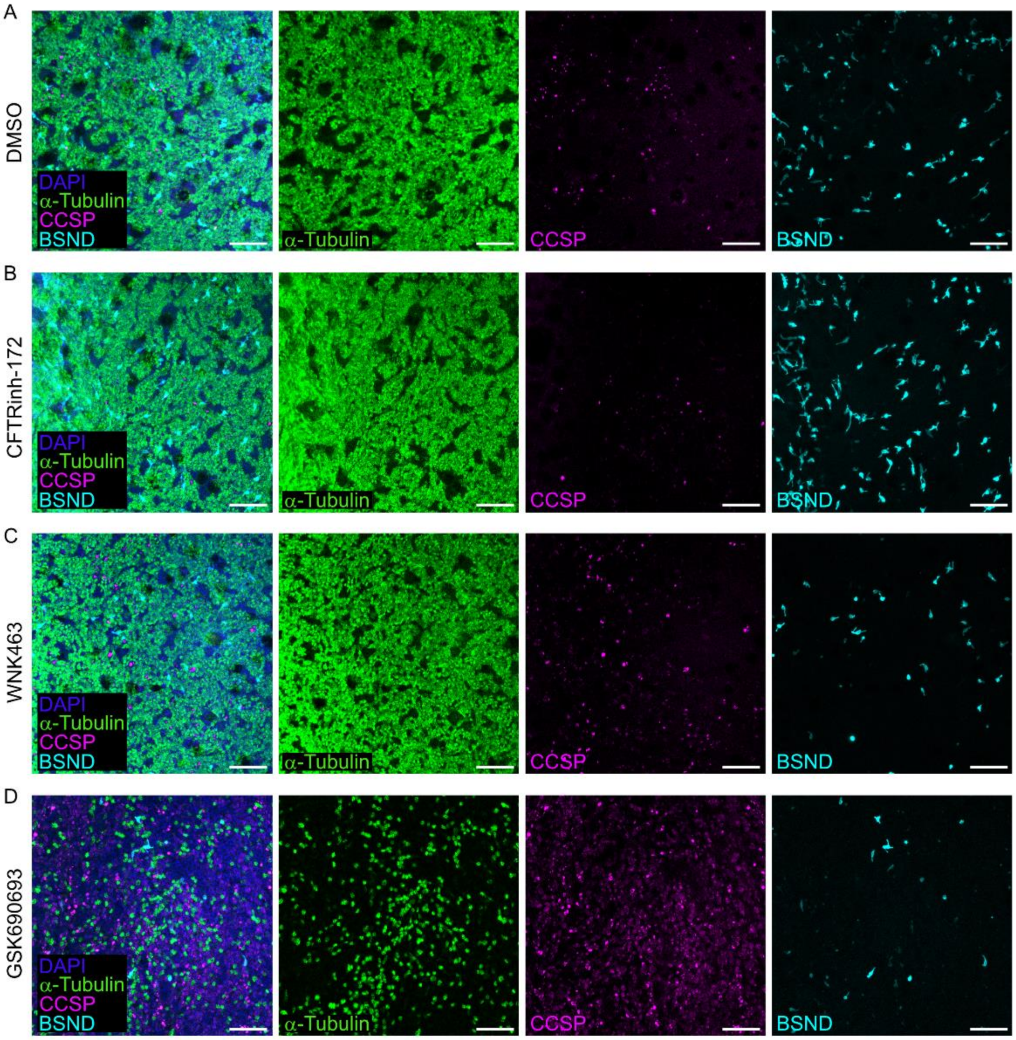


*Supplemental Figure 3: Reduced ciliated cell differentiation in ALI cultures treated with GSK690693.* A-D) Representative whole-mount immunostaining of α-tubulin+ ciliated cells, CCSP+ secretory cells, and BSND+ ionocytes in HBECs treated with DMSO (A), 5μM CFTRinh-172 (B), 0.3μM WNK463 (C), and 1μM GSK690693 (D) from ALI d0-24. All scale bars = 100μm.
